# A Comparison of PAM50 Molecular Subtypes and IHC Subtypes in Breast Cancer

**DOI:** 10.64898/2026.12.07.772137

**Authors:** Emi Ito, Yuka Yanagisawa, Reiko Honma, Mika Kawamura, Ibuki Yabuta, Susumu Matsukura, Munehiro Watanabe, Naoki Sawada, Gaku Morisawa, Yoshifumi Kawamura, Jun-ichi Imai, Shinya Watanabe

## Abstract

Breast cancer is a molecularly heterogeneous disease. In addition to conventional biomarkers such as ER, PR, and HER2, molecular subtype classification based on gene expression profiles is used to understand the biological characteristics of breast cancer. PAM50 is a widely used method for classifying breast cancer into five intrinsic subtypes based on the expression patterns of 50 genes. Although PAM50 subtypes generally correspond to immunohistochemical (IHC) subtypes, discordance is observed in some cases. In this study, we performed molecular subtype classification based on PAM50 centroids in 340 breast cancer cases with available IHC subtype information from F-ExpTissues, a large-scale dataset containing gene expression data from clinical specimens. Using expression data from 49 of the 50 PAM50 genes, we determined molecular subtypes based on Spearman’s rank correlations with publicly available PAM50 centroids and examined their association with IHC subtypes. A significant association was observed between PAM50 subtypes and IHC subtypes (*χ*^2^ = 345.4, *P <* 0.001, Cramér’s *V* = 0.50). Breast cancers classified as Luminal A, HER2-positive, or triple-negative by IHC generally corresponded to the PAM50 subtypes Luminal A, HER2-enriched, and Basal-like, respectively. In contrast, among cases classified as Luminal B (HER2-negative) by IHC, 46.2% were classified as Luminal A and 34.4% as Luminal B by PAM50. This discrepancy may reflect differences in classification criteria: IHC-based classification distinguishes between Luminal A and Luminal B (HER2-negative) using the Ki-67 or MIB-1 index, whereas PAM50 classification is based on the expression patterns of multiple genes.

## 1. Introduction

Breast cancer is a heterogeneous disease with diverse molecular characteristics. Clinicopathological factors, including the expression of estrogen receptor (ER), progesterone receptor (PR), and human epidermal growth factor receptor 2 (HER2), as well as histological grade, are widely used for breast cancer classification and treatment decisions [1]. However, differences in tumor biology and clinical course may be observed even among cases with similar clinicopathological characteristics. To capture this heterogeneity in breast cancer, Perou et al. proposed intrinsic molecular subtypes based on gene expression profiles, and Sørlie et al. subsequently demonstrated their clinical significance [2, 3].

PAM50 (Prediction Analysis of Microarray 50) classifies breast cancer into five intrinsic subtypes based on the expression patterns of 50 genes: Luminal A, Luminal B, HER2-enriched, Basal-like, and Normal-like [4]. Classification using PAM50 reflects the biological characteristics of breast cancer, and associations with prognosis and treatment response have been reported [4, 5]. In clinical practice, however, intrinsic molecular subtypes are often approximated using clinicopathological markers such as ER, PR, HER2, and Ki-67. Although immunohistochemical (IHC) subtypes such as Luminal A, Luminal B, HER2-positive, and triple-negative breast cancer (TNBC) generally correspond to intrinsic molecular subtypes based on gene expression profiles, the two classification systems are not identical, and discordance is observed in some cases [4, 6].

In particular, proliferation markers such as Ki-67 are used to distinguish between Luminal A and Luminal B in hormone receptor-positive, HER2-negative breast cancer. Cheang et al. proposed an IHC-based classification using a Ki-67 cutoff value of 14%, based on its correspondence with gene expression-based classification of Luminal A and Luminal B [7]. However, challenges remain in standardizing Ki-67 assessment methods and cutoff values [1, 8]. In PAM50, Luminal A and Luminal B are distinguished based on the expression patterns of multiple genes, including proliferation-related genes, rather than Ki-67 alone [4]. Since the classification principles differ between IHC subtypes based on clinicopathological markers and PAM50 subtypes based on gene expression profiles, examining the correspondence between the two is important for understanding the molecular diversity of breast cancer.

In this study, we used F-ExpTissues, a large-scale dataset containing microarray gene expression data from clinical specimens, to classify breast cancer cases into molecular subtypes by comparing their gene expression profiles with publicly available PAM50 centroids. We then examined the correspondence between the resulting PAM50 subtypes and IHC subtypes based on clinicopathological markers, focusing on agreement and disagreement between the two classification systems. In addition, we examined how changes in the Ki-67 or MIB-1 index cutoff values affected the correspondence between IHC and PAM50 subtypes in hormone receptor-positive, HER2-negative breast cancer.

## 2. Materials and Methods

### 2.1 Microarray Data and Study Samples

We used F-ExpTissues, a gene expression dataset derived from clinical samples and provided by the Fukushima Translational Research Foundation. The gene expression data were obtained as ratios relative to a common reference RNA and log2-transformed, as previously described [9].

We reviewed the case information accompanying F-ExpTissues and extracted information on ER, PR, HER2, Ki-67, and the MIB-1 index. Among the 792 breast cancer specimens in F-ExpTissues, we selected those for which IHC subtypes could be determined based on ER, PR, and HER2 information. For classification as Luminal A or Luminal B (HER2-negative), information on Ki-67 or the MIB-1 index was additionally required. When multiple specimens were available from the same patient, only one was selected, with preference given to primary tumor specimens over metastatic specimens. For bilateral breast cancer, only one specimen was included. A total of 340 cases were included in the analysis.

### 2.2 Subtype Classification by IHC

ER and PR were considered positive when at least 1% of tumor cells were reported as positive. When the percentage of positive cells was not reported, cases were considered positive if they were recorded as positive in the clinical information or had a J-score of 2 or higher. The J-score is a scoring method used in Japan, and a score of 2 indicates a tumor cell positivity rate of 1% to less than 10%. For HER2, cases were considered positive if they had an IHC score of 3+ or an IHC score of 2+ with gene amplification confirmed by in situ hybridization. Ki-67 and MIB-1 labeling indices reported in the clinical records were treated as equivalent measures of tumor cell proliferation, and a cutoff value of 20% was used in the primary analysis.

Among ER- or PR-positive, HER2-negative cases, those with a Ki-67 or MIB-1 index below 20% were classified as Luminal A, whereas those with an index of 20% or higher were classified as Luminal B (HER2-negative). Cases that were ER- or PR-positive and HER2-positive were classified as Luminal B (HER2-positive); those that were ER- and PR-negative but HER2-positive were classified as the HER2-positive subtype; and those that were negative for ER, PR, and HER2 were classified as TNBC.

### 2.3 Molecular Subtype Classification Using PAM50 Centroids

To determine molecular subtypes using PAM50 centroids, we used expression ratios for 49 of the 50 PAM50 genes, excluding *CENPF* (Gene ID: 1063), which was not represented on the F-ExpTissues microarray. We performed Z-score standardization across cases for the log2-transformed expression ratios of each gene and calculated Spearman’s rank correlation coefficients with the centroids of the five PAM50 intrinsic subtypes (Luminal A, Luminal B, HER2-enriched, Basal-like, and Normal-like). Each case was assigned to the subtype with the highest correlation coefficient. The subtypes assigned in this study are hereafter referred to as “PAM50 subtypes.” PAM50 centroids were obtained from publicly available data provided by the University of North Carolina (UNC) and used without further transformation [10].

### 2.4 Analysis of Concordance by Ki-67 Cutoff Value

In hormone receptor-positive, HER2-negative cases, we examined the correspondence between IHC subtypes and PAM50 subtypes using different cutoff values for the Ki-67 or MIB-1 index. Using cutoff values of 14%, 20%, 25%, 30%, and 35%, we reclassified the cases as Luminal A or Luminal B (HER2-negative) at each cutoff and calculated the concordance rates with the PAM50 subtypes. Concordance was defined as classification into Luminal A by both IHC and PAM50, or classification into Luminal B (HER2-negative) by IHC and Luminal B by PAM50. Concordance rates were calculated separately for each IHC-defined Luminal subtype, using the number of cases in the corresponding IHC group as the denominator.

### 2.5 Statistical Analysis

The association between PAM50 subtypes and IHC subtypes was evaluated using the chi-square test. The strength of the association was assessed using Cramér’s *V*. Statistical significance was set at *P* < 0.05.

### 2.6 Hierarchical Clustering

Using gene expression data from 49 genes and 340 cases, we performed hierarchical clustering of both genes and cases and generated a heatmap. For the analysis, we used the microarray data viewer F-Exprofiler® (provided by the Fukushima Translational Research Foundation). The heatmap displayed expression values without Z-score standardization. Euclidean distance and average linkage were used for hierarchical clustering.

## 3. Results

Among the 340 breast cancer cases classified using PAM50 centroids, Luminal A was the most common subtype, with 120 cases (35.3%), followed by Basal-like with 73 cases (21.5%), HER2-enriched with 68 cases (20.0%), Luminal B with 46 cases (13.5%), and Normal-like with 33 cases (9.7%) (Table 1). When PAM50 subtypes were compared with IHC subtypes, 61 of the 81 cases (75.3%) classified as Luminal A by IHC were also classified as Luminal A by PAM50. Furthermore, 37 of 49 HER2-positive cases (75.5%) were classified as HER2-enriched, and 56 of 88 TNBC cases (63.6%) were classified as Basal-like.

**Table 1.** Cross-tabulation of PAM50 and IHC Subtypes.

|  |  | IHC subtype |  |  |  |  | Total |
|  |  | Luminal A | Luminal B<br>(HER2 neg) | Luminal B<br>(HER2 pos) | HER2 pos | TNBC |  |
|---|---|---|---|---|---|---|---|
| PAM50 subtype | Normal-like | 12 | 5 | 1 | 4 | 11 | 33 |
|  | Luminal A | 61 | 43 | 8 | 2 | 6 | 120 |
|  | Luminal B | 5 | 32 | 9 | 0 | 0 | 46 |
|  | HER2-enriched | 1 | 4 | 11 | 37 | 15 | 68 |
|  | Basal-like | 2 | 9 | 0 | 6 | 56 | 73 |
| Total |  | 81 | 93 | 29 | 49 | 88 | 340 |

Note: pos, positive; neg, negative.

In contrast, among the 93 cases classified as Luminal B (HER2-negative) by IHC, 43 (46.2%) were classified as Luminal A, 32 (34.4%) as Luminal B, 5 (5.4%) as Normal-like, 4 (4.3%) as HER2-enriched, and 9 (9.7%) as Basal-like by PAM50, indicating that these cases were distributed across multiple PAM50 subtypes. Of the 29 cases classified as Luminal B (HER2-positive) by IHC, 11 (37.9%) were classified as HER2-enriched, 9 (31.0%) as Luminal B, 8 (27.6%) as Luminal A, and 1 (3.4%) as Normal-like; no cases were classified as Basal-like.

A significant association was observed between PAM50 subtypes and IHC subtypes (*χ*^2^ = 345.4, *df* = 16, *P <* 0.001). Cramér’s *V* , which indicates the strength of the association, was 0.50.

We also examined the effect of different Ki-67 or MIB-1 index cutoff values in 174 hormone receptor-positive, HER2-negative breast cancer cases. At cutoff values of 14%, 20%, 25%, 30%, and 35%, we compared the concordance rates between IHC and PAM50 subtypes (Table 2). As the cutoff value increased, the number of cases classified as Luminal A by IHC increased from 51 to 136, whereas the number classified as Luminal B (HER2-negative) decreased from 123 to 38. The concordance rates between IHC Luminal A and PAM50 Luminal A were 66.7%, 75.3%, 75.0%, 72.0%, and 70.6% at cutoff values of 14%, 20%, 25%, 30%, and 35%, respectively. In contrast, the concordance rates between IHC Luminal B (HER2-negative) and PAM50 Luminal B were 26.0%, 34.4%, 40.5%, 42.9%, and 47.4%, respectively, increasing with the cutoff value.

**Table 2.** Concordance Between IHC and PAM50 Subtypes at Different Ki-67 or MIB-1 Index Cutoffs.

|  | Cases by IHC subtype |  | Concordant cases with PAM50 (rate) |  |
| Ki-67/MIB-1 cutoff | Luminal A | Luminal B (HER2 neg) | Luminal A | Luminal B (HER2 neg) |
|---|---|---|---|---|
| 14% | 51 | 123 | 34 (66.7%) | 32 (26.0%) |
| 20% | 81 | 93 | 61 (75.3%) | 32 (34.4%) |
| 25% | 100 | 74 | 75 (75.0%) | 30 (40.5%) |
| 30% | 118 | 56 | 85 (72.0%) | 24 (42.9%) |
| 35% | 136 | 38 | 96 (70.6%) | 18 (47.4%) |

Note: The two columns on the left show the number of cases classified into each IHC subtype at each Ki-67 or MIB-1 index cutoff. The two columns on the right show the number and percentage of cases classified into the corresponding PAM50 subtype (Luminal A or Luminal B). Percentages were calculated using the number of cases in the corresponding IHC group as the denominator. neg, negative.

To visually assess the expression patterns of PAM50-related genes and the similarities among cases, we performed hierarchical clustering using the expression data of the 49 genes used for molecular subtype classification and generated a heatmap (Figure 1). Different gene expression patterns were observed across PAM50 subtypes. Basal-like and HER2-enriched cases formed relatively distinct clusters, whereas Luminal A and Luminal B cases showed some overlap.

**Figure 1.**
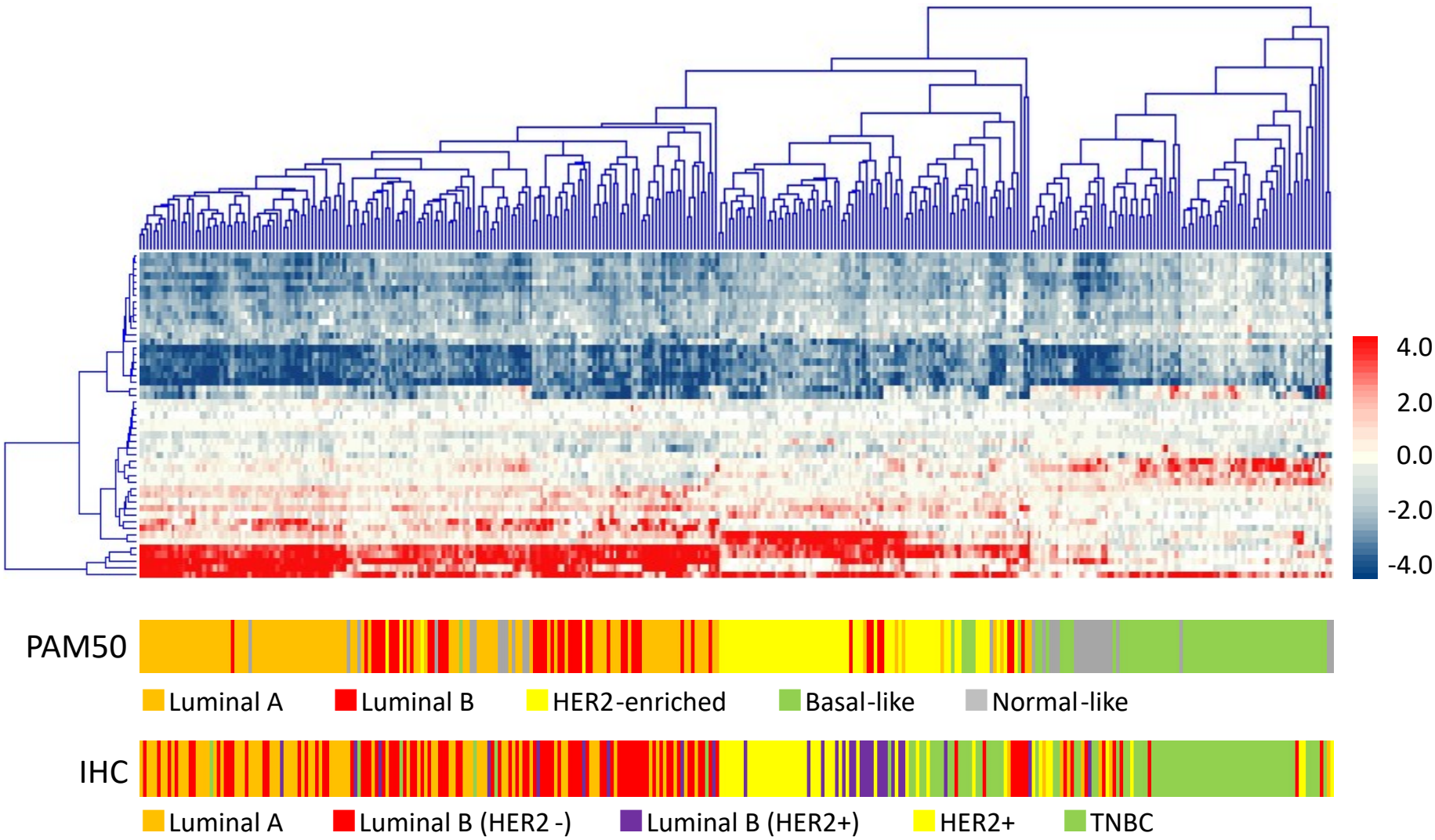
Hierarchical clustering analysis of 340 breast cancer cases based on the expression data of 49 genes comprising PAM50 The heatmap was generated using log2-transformed expression ratios without Z-score standardization. The upper color bar indicates PAM50 subtypes, while the lower color bar indicates IHC subtypes.

## 4. Discussion

Using expression data for 49 of the 50 PAM50 genes, we determined molecular subtypes for 340 breast cancer cases included in the F-ExpTissues dataset and examined their association with IHC subtypes. The results revealed a significant association between PAM50 subtypes and IHC subtypes (*χ*^2^ = 345.4, *P <* 0.001, Cramér’s *V* = 0.50). Of the cases classified as Luminal A by IHC, 75.3% were also classified as Luminal A by PAM50; 75.5% of HER2-positive cases were classified as HER2-enriched, and 63.6% of TNBC cases were classified as Basal-like. These results indicate that IHC-based subtypes and gene expression-based PAM50 subtypes are not completely concordant, although correspondence was observed for several major subtypes. This trend is consistent with previous reports examining the correspondence between IHC classification and gene expression-based subtypes [4, 6].

In contrast, cases classified as Luminal B (HER2-negative) by IHC showed relatively frequent discrepancies with PAM50 subtypes. Of the 93 cases, 32 (34.4%) were classified as Luminal B by PAM50, whereas 43 (46.2%) were classified as Luminal A. Similar discrepancies between Luminal subtypes have been reported previously [5, 6].

In IHC-based classification of Luminal A and Luminal B (HER2-negative), Ki-67, a marker of cell proliferation, is an important criterion. In this study, the two subtypes were classified using a cutoff value of 20% for the Ki-67 or MIB-1 index. In contrast, PAM50 classification is based on the similarity of expression patterns across multiple genes, including proliferation-related genes, to the centroids of the intrinsic subtypes, rather than on a single proliferation marker. Consequently, even among cases classified as Luminal B (HER2-negative) by IHC with a Ki-67 or MIB-1 index of 20% or higher, there may be cases whose overall gene expression profiles are closer to PAM50 Luminal A. Furthermore, Ki-67 assessment varies depending on the measurement method and observer, and challenges remain in standardizing cutoff values [8]. The cutoff values used for Ki-67-based subtype classification have varied over time. The St. Gallen 2011 consensus used a Ki-67 cutoff value of 14% to distinguish between clinicopathological surrogate subtypes corresponding to Luminal A and Luminal B (HER2-negative) [11]. The St. Gallen 2013 consensus subsequently noted that Ki-67 cutoff values for distinguishing high and low proliferation varied among institutions and that no standardized cutoff had been established. Nevertheless, a Ki-67 index of 20% or higher was supported as indicating high proliferation [1]. Thus, Ki-67-based classification of Luminal subtypes may vary depending on the cutoff value used.

In this study, when the cutoff values for the Ki-67 or MIB-1 index were changed, the concordance rate between IHC Luminal A and PAM50 Luminal A was relatively high at cutoff values of 20% and 25%. In contrast, the concordance rate between IHC Luminal B (HER2-negative) and PAM50 Luminal B increased as the cutoff value rose but remained at only 47.4%, even at a cutoff value of 35%. None of the cutoff values examined in this study achieved high concordance with PAM50 subtypes for both IHC Luminal A and Luminal B (HER2-negative). Thus, it may be difficult to achieve concordance between IHC-based Luminal subtype classification and PAM50 subtypes using only the Ki-67 or MIB-1 index as a proliferation marker. This suggests that the discordance may reflect not only the choice of cutoff value but also differences in the biological characteristics captured by the two classification methods.

Furthermore, hierarchical clustering using expression data for 49 genes showed that Basal-like and HER2-enriched formed relatively distinct clusters, whereas some overlap was observed between Luminal A and Luminal B. These findings visually suggest that the gene expression patterns of Luminal A and Luminal B were not always clearly separated in this dataset.

This study has several limitations. First, we assigned subtypes based on correlations between F-ExpTissues gene expression data and publicly available PAM50 centroids, but did not compare our subtype assignments with those generated by the R package genefu, which implements PAM50 subtype classification. We also did not assess the concordance between our subtype assignments and those obtained using the clinical Prosigna assay. Furthermore, differences in gene expression data preprocessing and normalization may have affected subtype assignments. *CENPF* , one of the 50 PAM50 genes, was not available in the F-ExpTissues dataset, so the analysis was performed using 49 genes. We cannot completely rule out the possibility that this omission affected subtype assignments in individual cases. Therefore, the PAM50 subtypes assigned in this study should be regarded as subtype assignments inferred from gene expression data for research purposes rather than as clinically validated classifications. Second, our IHC-based classification of Luminal A and Luminal B (HER2-negative) was based on the Ki-67 or MIB-1 index without incorporating PR expression levels, and therefore did not fully correspond to the St. Gallen 2013 surrogate subtype definitions [1]. Third, sufficient clinical information on treatment, treatment response, and prognosis was not available in this dataset, preventing us from evaluating the associations of the inferred PAM50 subtypes with treatment response or prognosis.

## 5. Conclusions

In this study, we used F-ExpTissues to examine the correspondence between gene expression-based molecular subtypes and IHC subtypes in breast cancer. In an analysis of 340 breast cancer cases, a significant association was observed between IHC subtypes and PAM50 subtypes, whereas discrepancies between the two classifications were common among cases classified as Luminal B (HER2-negative) by IHC. These discrepancies were not fully resolved by changing the cutoff values for the Ki-67 or MIB-1 index examined in this study, suggesting that they may reflect differences between classification based on clinicopathological markers and classification based on the expression patterns of multiple genes.

## Acknowledgments

We would like to express our sincere gratitude to the staff of the Translational Research Center at Fukushima Medical University, the Fukushima Translational Research Foundation, and Medicrome, Inc. for their support in conducting this study.

## Ethics and Sample Sources

Most samples included in F-ExpTissues were derived from clinical specimens obtained from patients who provided informed consent, with the approval of the Ethics Committee of Fukushima Medical University. The samples were anonymized after collection. A small proportion of the samples were derived from commercially available tissue or RNA.

## Data Availability

The F-ExpTissues dataset used in this study is not publicly available due to institutional policies and restrictions on commercial use. Researchers interested in accessing the dataset may obtain it through a formal data purchase agreement with the Fukushima Translational Research Foundation.

